# Concentration Dependent Molecular Interactions of Fingolimod with Bacterial Membranes: Insights from MARTINI 3 Coarse-Grained Simulations

**DOI:** 10.64898/2026.12.11.773253

**Authors:** Jitendriya Swain, Jhili Mishra

## Abstract

Fingolimod is an amphiphilic sphingosine analogue and FDA approved drug used to treat relapsing multiple sclerosis. Recently, it has developed lots of attention due to its possible antibacterial and antibiofilm properties. However, the molecular mechanism of interaction between fingolimod with bacterial membrane lipids remains poorly understood. Here, we have used MARTINI 3 coarse-grained molecular dynamics simulations to investigate the concentration-dependent behaviour of fingolimod in aqueous solution and in a biomimetic bacterial membrane system. The finding of this study suggested surface accumulation, preferential association with anionic lipids, and concentration-dependent changes in lipid mobility as key features of fingolimod–membrane interaction. Fingolimod also preferentially associates with anionic POPG over zwitterionic POPE and alters lipid packing and lateral mobility. This study provides molecular-level insight into fingolimod self-assembly and its potential membrane-mediated antibacterial activity.

## Introduction

Fingolimod is an FDA approved drugs for the treatment of relapsing multiple sclerosis ^1–4^. It is a positively charged amphiphilic molecule with structural similarities to sphingosine, which interacts with lipid bilayer even in the absence of a protein target ^5–7^. The amphiphilic properties and ability to disrupt lipid membrane create a lot of interest in their potential application as antibacterial or antibiofilm agent, particularly as alternative strategies for combating multidrug resistant bacteria ^8–13^. Recent studies have shown that, fingolimod affect a range of bacterial pathogens like *Staphylococcus aureus* and *Staphylococcus epidermidis*, *Acinetobacter baumannii*, *Escherichia coli*, and *Pseudomonas aeruginosa* ^10,11,13^. Fingolimod reduces bacterial viability, inhibits biofilm formation, and interferes with quorum-sensing signalling pathways associated with bacterial virulence and biofilm development ^8–13^. In this area of research, Niazy *et al* demonstrated the concentration dependent reductions in *P. aeruginosa* biofilm biomass along with alteration in virulence factors and bacterial survival ^10^.

From literature reports, it is cleared that, fingolimod can affect bacteria through a combination of direct membrane effect, changes in cell-envelope integrity, and interference with biofilm-associated processes ^8–13,25,26^. However, most experimental studies have focused on bacterial growth, membrane permeability, or biofilm phenotypes. These studies show that fingolimod interacts with bacterial membranes, but provide limited information about how it interacts with individual membrane lipids at the molecular level. In particular, the relationship between fingolimod self-aggregation in solution, membrane association, lipid-specific interactions, and subsequent membrane reorganisation remains poorly understood. Molecular dynamics (MD) simulations provide a useful complementary approach because they allow these processes to be followed at molecular resolution ^14–18^. However, studying drug aggregation, membrane insertion, and membrane reorganisation over hundreds of nanoseconds to microseconds can be computationally demanding by using all-atom simulations, especially when several drug concentrations need to be compared. Coarse-grained (CG) MD simulations overcome some of these limitations by reducing the number of particles while retaining the major chemical features of the system. In particular, the MARTINI 3 force field provides a useful balance between molecular detail and computational efficiency, making it suitable for studying concentration-dependent interactions between amphiphilic molecules and lipid membranes over longer timescales ^14,16^.

In the present study, we have used MARTINI 3 coarse-grained MD simulations to investigate how fingolimod behaves at different concentrations, both in aqueous solution and in contact with a bacterial-mimetic POPE:POPG (8:2) bilayer. This study offers molecular-level insights into how fingolimod concentration affects its self-association, membrane binding, and interactions with individual lipid species. It also helps to understand how the aggregation behaviour of fingolimod may contribute to membrane perturbation and provide a molecular framework for considering its potential off-target and antimicrobial membrane activity.

## Results

### Aqueous phase aggregations of Fingolimod

The coarse-grained beads representation of fingolimod, POPE, and POPG are shown in Figure 1. The concentration of the fingolimod has been varied from 20 to 157 mM. These concentrations are not intended to represent the concentration considered during clinical treatment. Instead, they were selected as a computational concentration series that allow the intrinsic membrane activity and self-association of fingolimod to be examined over a broad range (below and above its aqueous self-association threshold).

**Figure 1:**
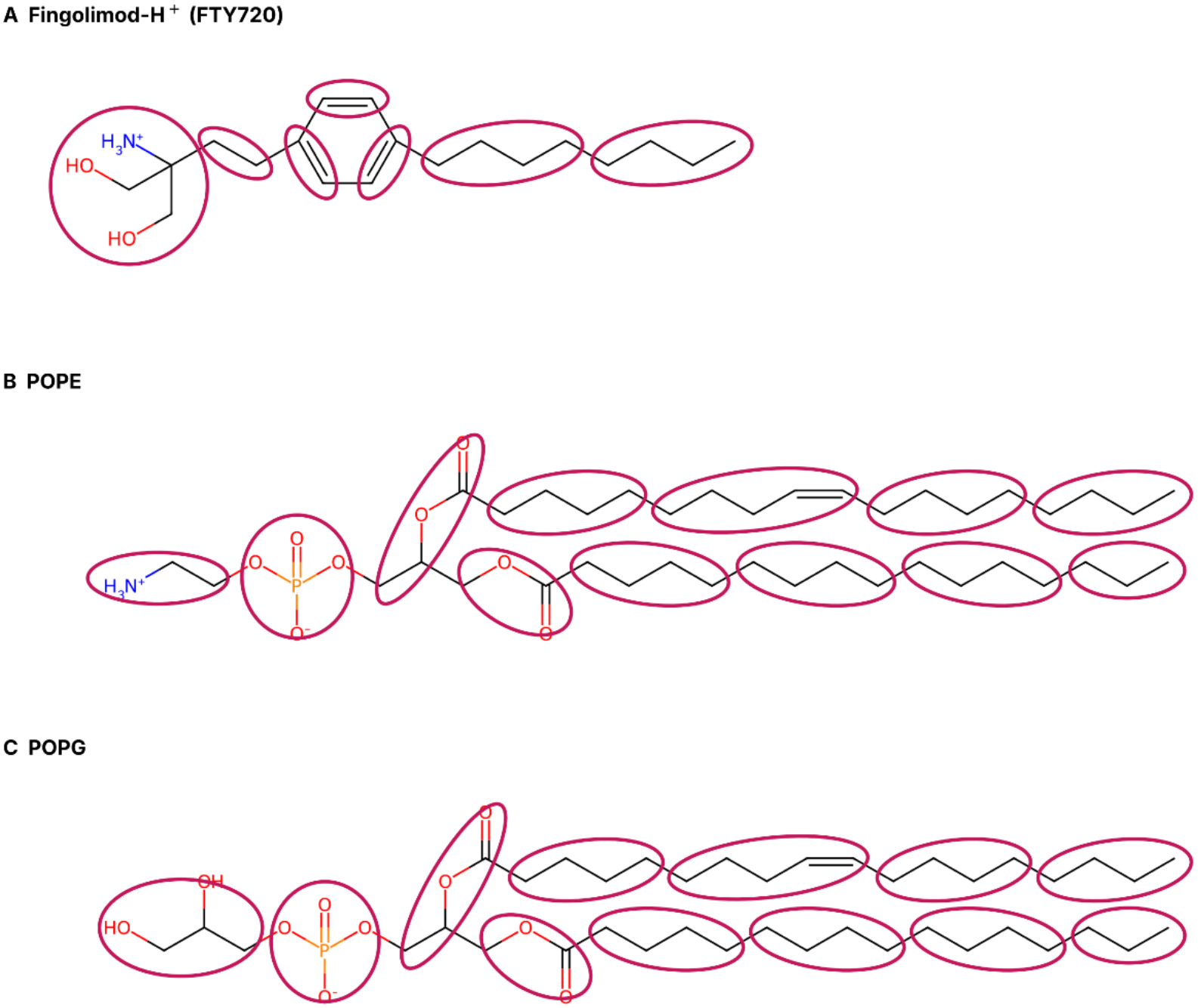
Schematic diagram showing coarse-grained beads for the fingolimod and lipids used in this study

Aggregation behaviours of fingolimod in bulk water has been shown in Figure 2A. Radial distribution function (RDF) analysis of different concentrations of fingolimod (Figure 2B) confirmed a well-defined first peak at r = 1.0-1.2 nm at all tested concentration. This result suggests a close-range self-association of fingolimod rather than a randomly dispersed molecule. The higher amplitude of this g(r) peak 11.3 was observed at concentration 79 mM, followed by decrease in peak value at 118 mM (g(r) ≈ 8.7) and 157 mM (g(r) ≈ 5.3). This behaviour of the RDF with increase in fingolimod aggregation clearly understood from the cluster analysis, which provides a clear picture on this decreasing behaviour (Figure 2C; Table 1). The mean cluster size increases steadily from 1.9 ± 0.3 molecules at 20 mM to 9.5 ± 1.0 at 39 mM, 19.8 ± 0.5 at 79 mM and 29.2 ± 1.7 at 118 mM. At the highest concentration of 157 mM, the mean cluster size decreases slightly to 24.7 ± 2.7 molecules. This decrease was associated with the formation of two competing clusters rather than one dominant cluster. Accordingly, the fraction of molecules in the largest cluster decreases from 72.9 % at 118 mM to 61.8 % at 157 mM. Importantly, the largest cluster itself continue to increase in size, reaching 40 molecules at 157 mM. Overall, the cluster analysis suggests a concentration-dependent aggregation process. At 20 mM, fingolimod was present mainly as monomers and small oligomers, with only about 38 % of the molecules belonging to the largest cluster. As the concentration increases from 39 to 118 mM, fingolimod molecules increasingly associated with each other, resulting in the formation of a single dominant aggregate. At 79 mM, nearly all molecules (98.8%) were present in the largest cluster, indicating strong self-association under these simulation conditions. At 157 mM, the aggregate became sufficiently large that, it was no longer maintained as a single stable cluster and instead showed alternating splitting into two clusters. This behaviour is also reflected in the large fluctuations in the cluster-size trajectory, where the largest cluster occasionally for fractions of pico second reached 40 molecules (Figure 2C). Although the RDF does not increase continuously with concentration, the cluster analysis clearly shows that fingolimod aggregation becomes progressively stronger with increasing concentration, with the highest concentration leading to the formation of large but less stable aggregate.

**Figure 2:**
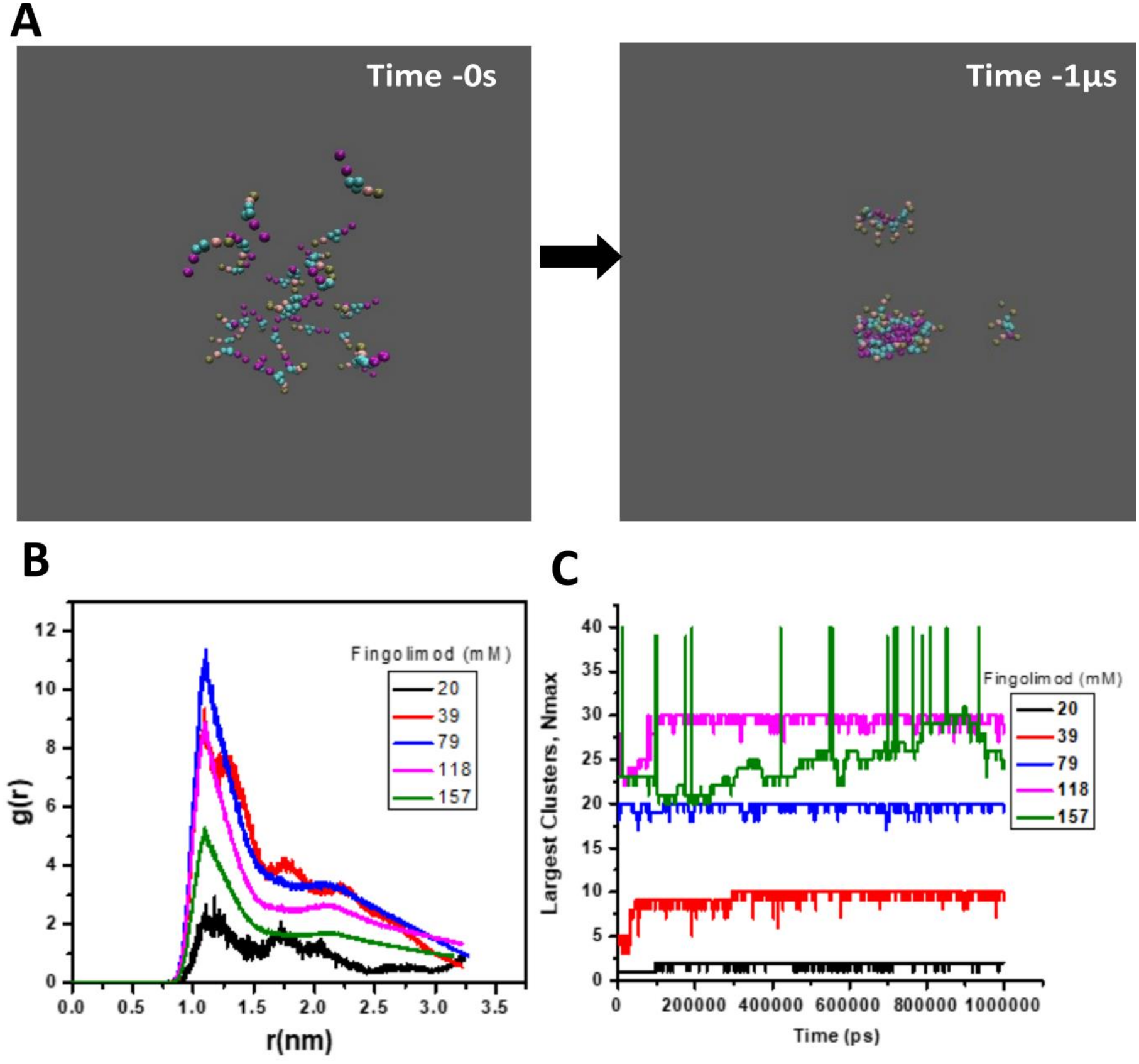
Concentration-dependent aggregation of fingolimod: **(A)** initial and final (1 µs) snapshots, **(B)** radial distribution functions, and **(C)** largest cluster size over time at 20-157 mM.

**Table 1:** Aqueous phase clusters analysis data of fingolimod.

| **Fingolimod (mM)** | **Mean Nm** | **Max. molecule in cluster** | **N<sub>max</sub>** | **Fraction in largest cluster** | **Mean %** | **Mean no. of clusters** |
|---|---|---|---|---|---|---|
| 20 | 1.88 ± 0.32 | 2 | 2 | 0.37 ± 0.07 | 37.55 | 3 |
| 39 | 9.54 ± 0.95 | 8 | 10 | 0.95 ± 0.09 | 95.45 | 1 |
| 79 | 19.75 ± 0.46 | 18 | 20 | 0.98 ± 0.02 | 98.75 | 1 |
| 118 | 29.16 ± 1.70 | 24 | 30 | 0.72 ± 0.04 | 72.91 | 1 |
| 157 | 24.71 ± 2.71 | 19 | 40 | 0.61 ± 0.06 | 61.77 | 2 |

### Localization and membrane insertion of Fingolimod in bacterial membrane

Depending on the bacterial species and growth conditions, phosphatidylethanolamine (PE) and anionic lipid phosphatidylglycerol (PG) are the main lipid contribution to the membrane composition of both Gram-positive and Gram-negative bacteria ^19–24^. A typical PE:PG composition is approximately 3:1 to 4:1, although the exact composition varies between species ^19–24^. Thus, a POPE: POPG (8:2) lipid composition was used throughout this study.

The distribution and insertion of fingolimod molecules into the lipid bilayer, before and after the MD simulations are shown in Figure 3A. The corresponding root means square deviation (RMSD) profiles (Figure 3B) describe the positional and conformational changes of the fingolimod molecules relative to their initial configuration during the simulation. At 20 mM, the RMSD remains relatively low, at approximately 2.0–2.5 nm, indicating limited rearrangement of the fingolimod molecules. With increasing concentration, the RMSD progressively increased, reaching approximately 4.0–4.5 nm at 157 mM. This increase is consistent with the formation of larger fingolimod aggregates that undergo greater positional rearrangement and explore a wider range of configurations during the simulation. Thus, the higher RMSD at increasing concentration likely reflects the greater dynamic behaviour of the fingolimod aggregates, including changes in the relative positions of individual molecules within the assemblies.

**Figure 3:**
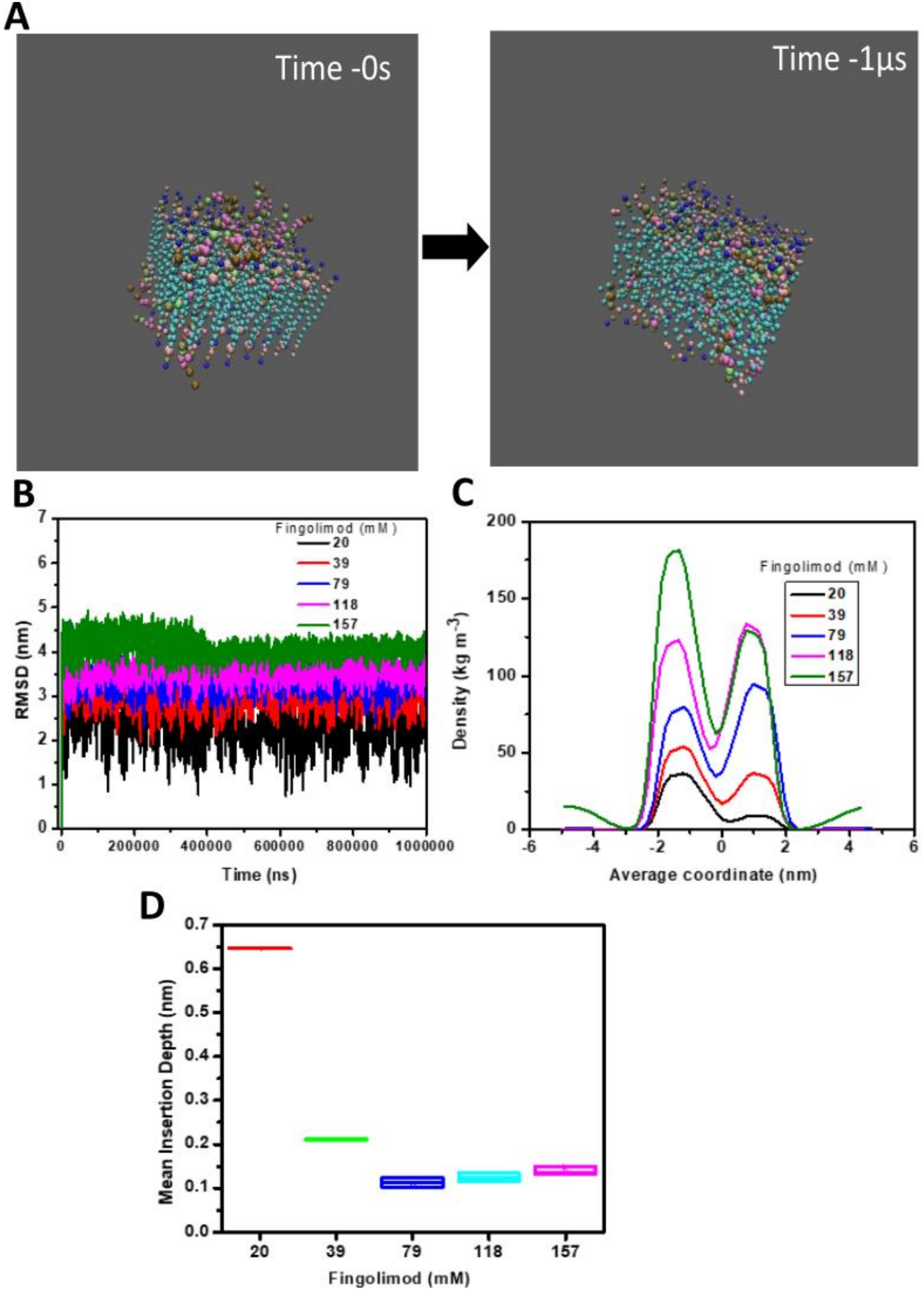
Concentration-dependent interaction of fingolimod with the lipid bilayer. **(A)** Snapshots at 0 s and 1 µs. **(B)** RMSD over time. **(C)** Density profiles of fingolimod along the bilayer normal. **(D)** Mean insertion depth at 20-157 mM.

The mass-density profile of fingolimod along the bilayer normal has been shown in Figure 3C. It shows two distinct peaks at the two membrane interfaces, indicating a preferential localization of fingolimod near the lipid headgroup regions (SI Figure 1). The height of these interfacial peaks increases progressively with bulk concentration, from approximately 35 kg m⁻³ at 20 mM to 53 kg m⁻³, 95 kg m⁻³, 123 kg m⁻³ and 180 kg m⁻³ at 39, 79, 118 and 157 mM, respectively. Thus, increasing the bulk concentration results in a significant five times increase in the local density of fingolimod at the membrane interface.

The membrane insertion depth of fingolimod has been shown in Figure 3D. At 20 mM, fingolimod had a mean insertion depth of about 0.65 nm, indicating that the molecules could penetrate relatively deeply into the upper part of the hydrophobic acyl-chain region (SI figure 2). This depth decreases sharply to 0.21 nm at 39 mM and then remains relatively low, between 0.11 and 0.14 nm, from 79 to 157 mM. This behaviour can be explained by the concentration-dependent aggregation observed in the simulations. At 20 mM, fingolimod was mainly present as individual molecules or small oligomers. These smaller assemblies are more flexible and can insert through their hydrophobic tail deeper into the membrane. As the concentration increases, fingolimod forms much larger aggregates, with approximately 72–99% of the molecules present in the largest cluster between 39 and 118 mM. These larger assemblies appear to remain mainly at the membrane surface rather than penetrating deeply into the hydrophobic core. Therefore, increasing fingolimod concentration leads to greater accumulation at the membrane interface, but not to deeper membrane insertion. Instead, the drug molecule increasingly forms large surface-associated aggregates.

## Concentration dependent effect of fingolimod on lipid membrane

Fingolimod aggregation affects the overall structure of the lipid bilayer, as represented in Figure 4. The area per lipid (APL), increases steadily with increasing fingolimod concentration as shown in Figure 4A. The APL increases from 0.629 nm² in the drug-free membrane to 0.638, 0.646, 0.665, 0.685 and 0.703 nm² at 20, 39, 79, 118 and 157 mM, respectively. This corresponds to an increase of about 12 % at the highest concentration. The gradual increase in APL suggests that fingolimod accumulates at the membrane interface and increases the spacing between neighbouring lipid headgroups. Although the membrane expanded laterally, the bilayer thickness (Figure 4B) remains unchanged. The thickness stays approximately 3.9 nm–4.05 nm across all concentrations, with no clear concentration-dependent trend. This suggested that the increase in membrane area was not accompanied by significant compression of the hydrophobic acyl-chain region. Instead, the additional space created by fingolimod appears to be accommodated mainly near the lipid headgroups and in the more flexible polar region of the membrane.

**Figure 4:**
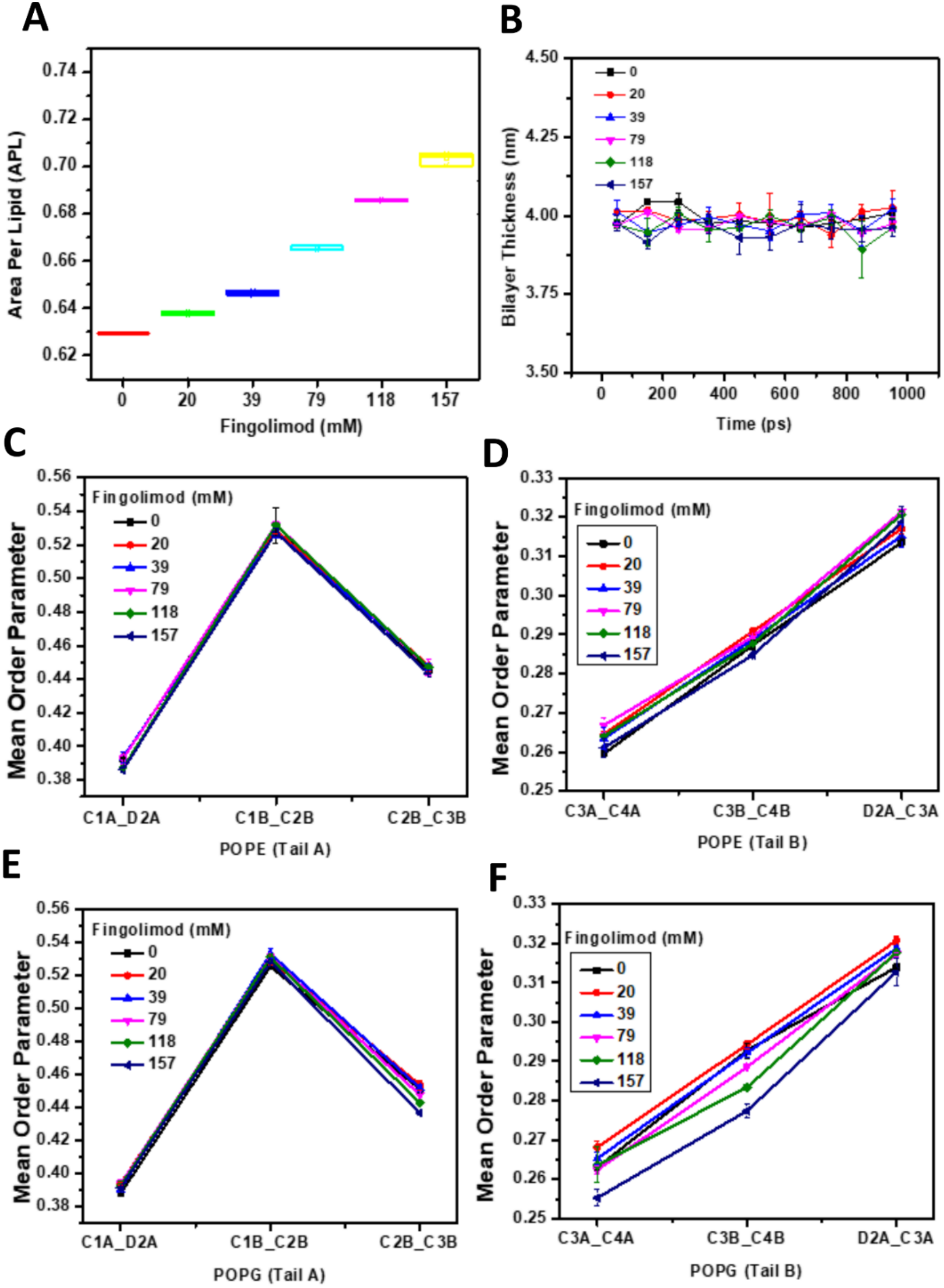
Effect of fingolimod on bilayer structure at 0-157 mM. **(A)** Area per lipid. **(B)** Bilayer thickness. **(C-F)** Mean acyl-chain order parameters of POPE Tail A **(C)** and Tail B **(D)** and POPG Tail A **(E)** and Tail B **(F).**

The acyl-chain order parameters provide further support for this interpretation (Figure 4C–F). The order parameter profiles of both POPE tails (Figures 4C and 4D) and POPG Tail A (Figure 4E) were very similar across the different fingolimod concentrations, indicating that fingolimod had little effect on the overall ordering of these lipid chains. However, a significant change was observed for POPG Tail B (Figure 4F) at the highest concentration of 157 mM. At this concentration, the order parameter decreases slightly around the C3A–C4A and C3B–C4B bonds, with the value at C3B–C4B decreasing to approximately 0.277 compared with 0.285–0.294 at the lower concentrations. The order parameter then approaches towards the similar value around the centre of the bilayer. Together, these results suggest that fingolimod mainly affects the membrane interface rather than disrupting the bilayer core. At higher concentrations, its preferential association with POPG may cause a small local loosening of POPG tail packing, while the overall bilayer remains well organized. Thus, fingolimod can increase membrane expansion and produce local changes in lipid packing without causing major disruption of the overall bilayer structure at these particular concentrations range.

### Membrane-bound clustering of Fingolimod

To get a better idea about the fingolimod-membrane interaction we have examined the aggregation behaviour of fingolimod in the membrane surface. Cluster analysis of the membrane-associated fingolimod (Figure 5; Table 2) shows a clear and steady increase in aggregate size with concentration. The mean cluster size increases from 1.23 ± 0.45 molecules at 20 mM to 1.71 ± 0.65, 2.87 ± 1.01, 4.04 ± 1.34 and 6.27 ± 1.78 molecules at 39, 79, 118 and 157 mM, respectively. Similarly, the largest cluster increases from 2 molecules at 20 mM to 5, 10, 13 and 23 molecules at the corresponding higher concentrations. Unlike the bulk solution, where some fragmentation was observed at the highest concentration, the membrane-associated fingolimod shows a continuous increase in cluster size without a clear decrease at 157 mM.

**Figure 5:**
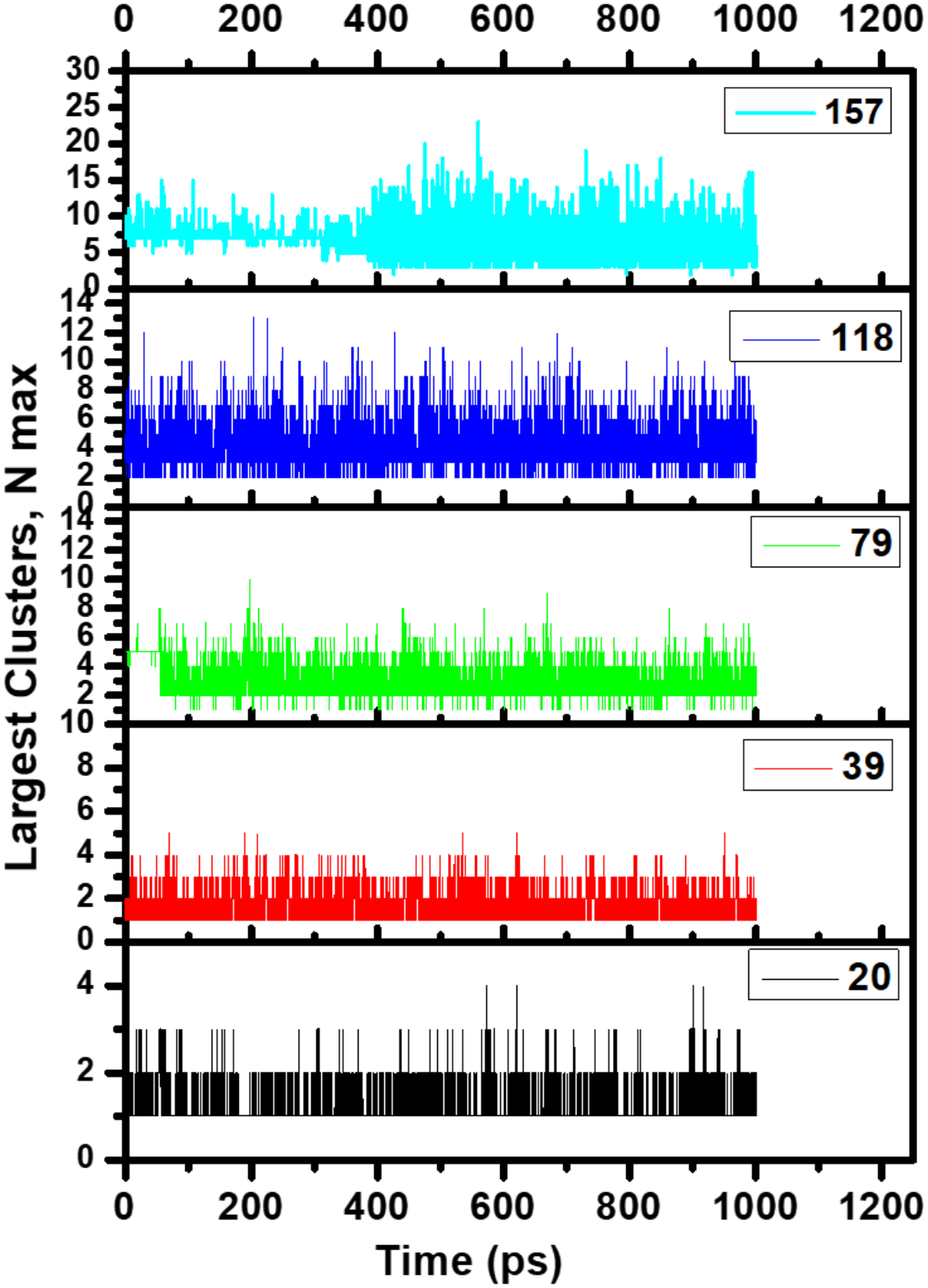
Largest fingolimod cluster size (N_max_) over time in the presence of the POPE:POPG bilayer at 20-157 mM.

**Table 2:**
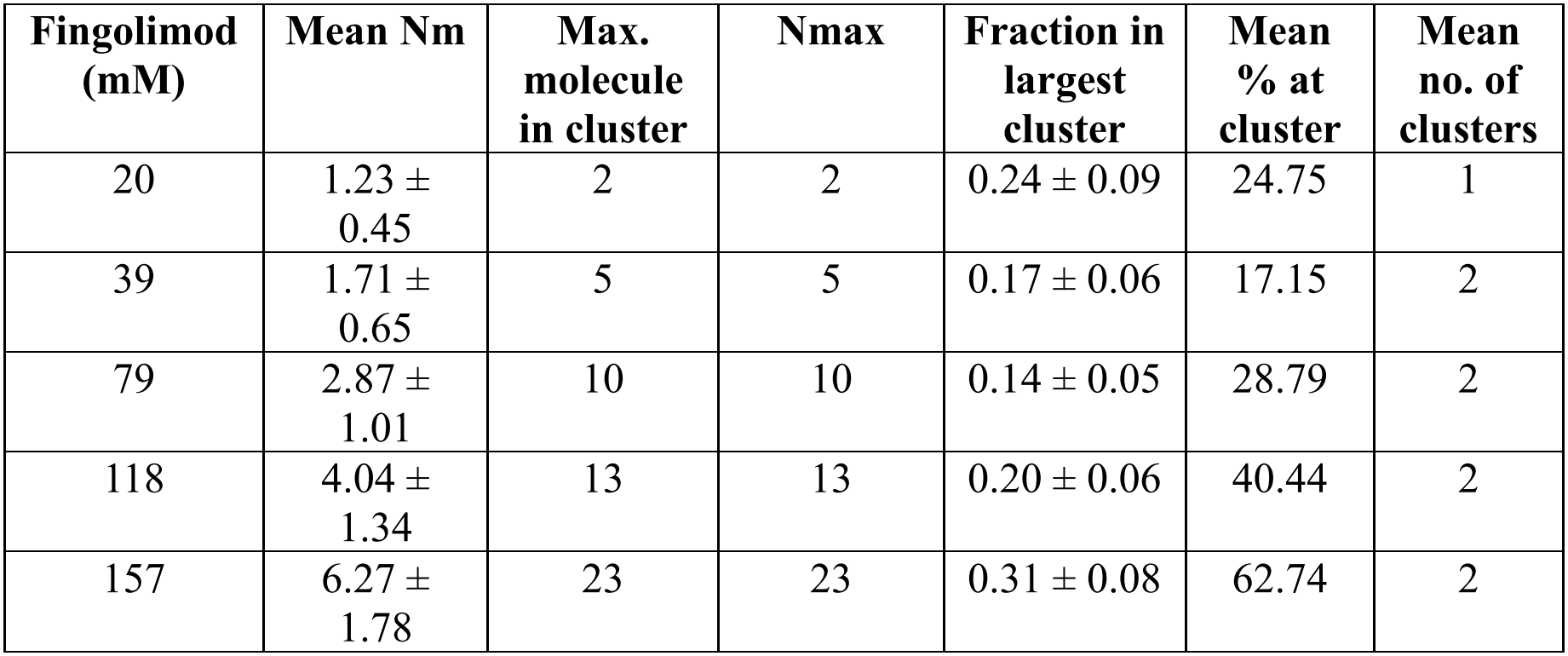
Membrane-bound clustering data of Fingolimod.

| **Fingolimod (mM)** | **Mean Nm** | **Max. molecule in cluster** | **Nmax** | **Fraction in largest cluster** | **Mean % at cluster** | **Mean no. of clusters** |
|---|---|---|---|---|---|---|
| 20 | 1.23 ± 0.45 | 2 | 2 | 0.24 ± 0.09 | 24.75 | 1 |
| 39 | 1.71 ± 0.65 | 5 | 5 | 0.17 ± 0.06 | 17.15 | 2 |
| 79 | 2.87 ± 1.01 | 10 | 10 | 0.14 ± 0.05 | 28.79 | 2 |
| 118 | 4.04 ± 1.34 | 13 | 13 | 0.20 ± 0.06 | 40.44 | 2 |
| 157 | 6.27 ± 1.78 | 23 | 23 | 0.31 ± 0.08 | 62.74 | 2 |

Interestingly, the aggregates formed on the membrane were much smaller than those observed in bulk solution at the same concentrations. At 157 mM, the largest membrane-associated cluster contained 23 molecules compared with 40 molecules in bulk solution. In addition, less than 63% of membrane-associated fingolimod molecules were present in the largest cluster at any concentration, whereas this value reached nearly 99% in bulk solution. This difference may arise because fingolimod is also interacting with lipid molecules at membrane surface, which limits the extent to which molecules self-assembled. The interactions with membrane lipids help the fingolimod to distributed among several smaller aggregates rather than allowing all molecules to form one large cluster. These observations suggested that the lipid-drug interactions are predominated over drug-to-drug interactions.

The time-dependent cluster profiles (Figure 5) further show that, both the average cluster population and its fluctuations increase with increasing concentration of fingolimod. At 157 mM, particularly after approximately 400 ns, the cluster size showes much larger fluctuations, suggesting that membrane-associated fingolimod aggregates are highly dynamic. Rather than forming one stable structure, fingolimod molecules appear to continuously associate and dissociate on the membrane surface, with this behaviour becoming more pronounced at higher concentrations.

### Fingolimod interactions with anionic lipid POPG and Binding energy

Since the lipid-drug interaction is predominant over drug-drug interaction at the membrane surface, it is necessary to understand the selectivity of fingolimod towards lipids. In this work, we have calculated the radial distribution functions (RDFs) between fingolimod and POPE or POPG (Figure 6A, B). Both lipids have been shown a clear first peak at about 0.47 nm, suggesting that fingolimod is mainly located close to the lipid headgroups. However, the RDF peak for POPG is much higher (g(r) = 5.9–6.0) than that for POPE (g(r) =3.7–3.8). This difference has been observed for all concentration dependent studies. The second peak, around 0.9–1.0 nm, also shows slightly higher RDF values for POPG (2.2–2.8) than for POPE (2.0– 2.3). The higher RDF peak for POPG indicates that fingolimod is more frequently found near POPG than near POPE. The first peak is approximately 1.6 times higher for POPG, suggesting stronger local association with this lipid. This preference can be explained by electrostatic interaction phenomena. Fingolimod is positively charged because of its protonated amine group, whereas POPG carries a negatively charged headgroup. This creates a favourable electrostatic attraction between fingolimod and POPG. In contrast, POPE is zwitterionic and therefore provides a less favourable electrostatic environment for the positively charged fingolimod molecule. Thus, the RDF results suggest that fingolimod preferentially associates with the anionic POPG lipid, supporting the contribution of electrostatic interactions to its membrane association. Importantly, the RDF suggested the local enrichment of fingolimod near POPG lipid. We have also examined, how fingolimod concentration affects the lateral diffusion of POPG (Figure 6C). At the lowest concentration (20 mM), POPG showed the highest diffusion coefficient, 130 µm² s⁻¹. At this concentration, fingolimod mainly forms small clusters, such as monomers and dimers, which have a limited effect on lipid movement. As the fingolimod concentration increases, POPG diffusion decreases and reached a minimum at 79 mM (39.5 µm² s⁻¹). This reduction in diffusion is consistent with the formation of larger size fingolimod clusters within the membrane. At 79 mM, the largest cluster consist of 10 fingolimod molecules, and approximately 28.8% of the molecules are present in this largest cluster. At higher concentrations, the POPG diffusion coefficient increases to approximately 70.05 µm² s⁻¹ at 118 mM and 88.9 µm² s⁻¹ at 157 mM. This increase may be related to the redistribution of fingolimod into several smaller clusters rather than one dominant cluster. Therefore, the membrane becomes less restricted than in the condition where a large, slowly moving aggregate is formed. Which is well corelated with our fingolimod clusters analysis. These results indicate that fingolimod concentration strongly influences both its clustering and the mobility of the surrounding lipids. The lowest diffusion occurs when fingolimod forms a relatively large membrane-associated cluster, whereas further increases in concentration lead to the redistribution among multiple clusters and partial recovery of lipid mobility.

**Figure 6:**
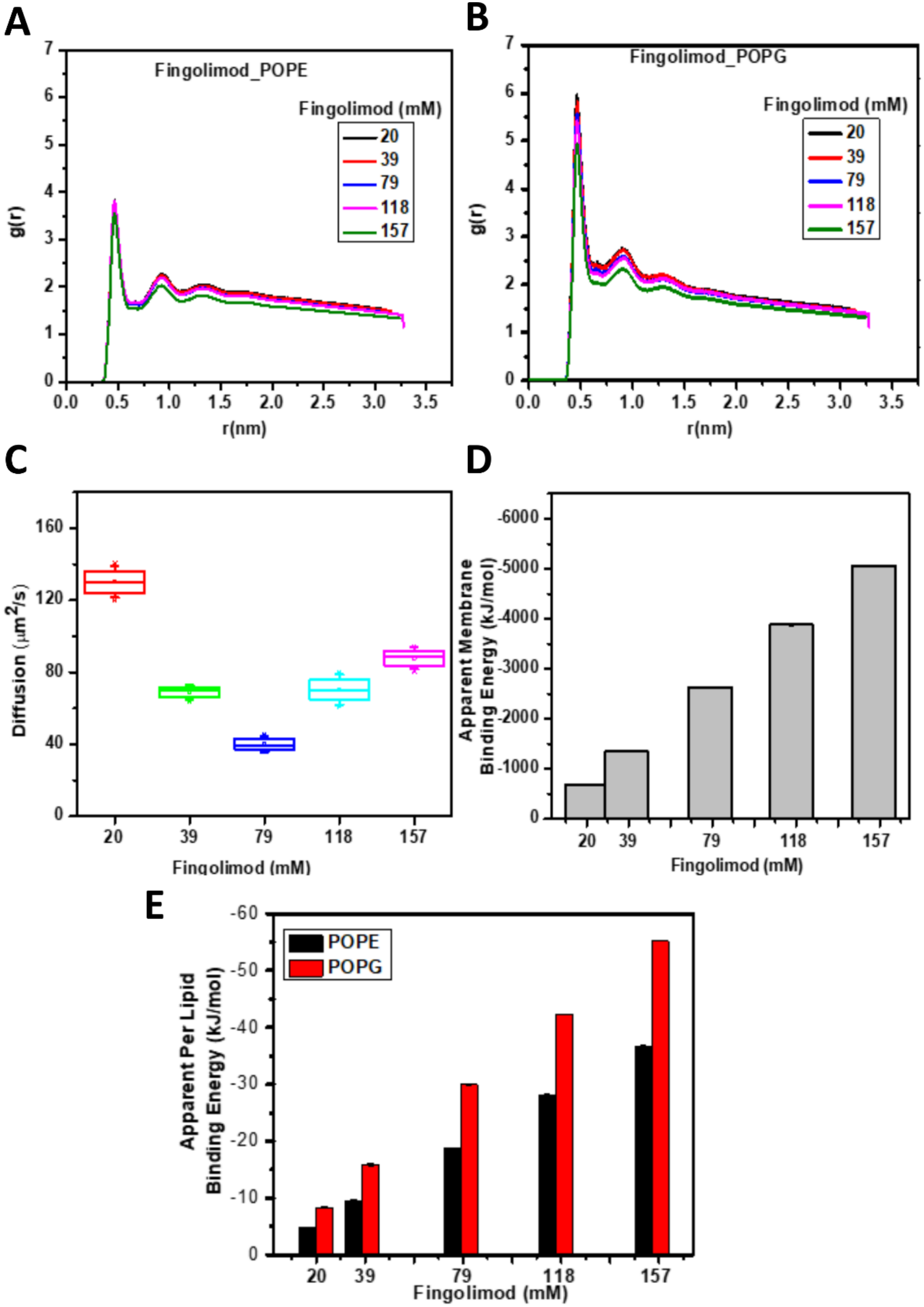
Fingolimod-lipid interactions in the POPE: POPG bilayer at 20-157 mM. **(A, B)** Radial distribution functions of fingolimod with POPE and POPG. **(C)** Fingolimod lateral diffusion coefficient. **(D)** Apparent total membrane binding energy. **(E)** Apparent per-lipid binding energy for POPE and POPG.

The apparent membrane binding energies between fingolimod and the bacterial membrane lipids have been shown in Figure 6D. The apparent membrane binding energy increases from −679.52 ± 3.01 kJ/mol at 20 mM to −5066.90 ± 10.04 kJ/mol at 157 mM. These results suggest that, the increasing contribution of fingolimod molecules to the total apparent binding energy of the membrane system. Figure 6E shows the normalized apparent binding energy of fingolimod towards each POPE and POPG lipid molecules. To account for the unequal abundance of POPE and POPG in the membrane, the apparent binding energy has been normalized by the number of molecules of each lipid type. The normalized apparent binding energy per POPE molecule increases from −4.708 ± 0.121 kJ/mol at 20 mM to −36.684 ± 0.101 kJ/mol at 157 mM. Similarly, the normalized apparent binding energy per POPG molecule increases in magnitude from −8.303 ± 0.640 to −55.215 ± 0.010 kJ/mol over the same concentration range (Figure 6E). At every concentration examined, the normalized interaction energy was more negative for POPG than for POPE, indicating a stronger average contribution of POPG to the fingolimod–lipid interaction energy on a per-lipid basis.

The difference between the two lipid types was evident even at the lowest concentration studied. At 20 mM, the magnitude of the normalized POPG apparent binding energy was approximately 1.76 times that of POPE. This difference persisted across the concentration range, with a ratio of approximately 1.51 at 157 mM. These findings are consistent with the RDF analysis, which showed a higher first peak for POPG than for POPE, suggested greater enrichment of fingolimod in the local environment of the anionic lipid.

Thus, the apparent binding energy analysis, together with the RDF results, support preferential association of fingolimod with POPG in the POPE/POPG membrane. The negatively charged POPG headgroup may contribute to this preference through electrostatic interactions with protonated fingolimod, alongside hydrophobic interactions involving the lipid–drug interface.

## Discussions

Fingolimod is amphiphilic in nature and can interact with both water and lipid membranes. In the aqueous phase, at 20 mM, it exists mostly as monomers and small groups. Above 39 mM, it quickly self-assembles into aggregates. Above 79 mM, almost every molecule (about 99%) stays in the same cluster. At 157 mM, the large aggregate becomes unstable and continuously splits into smaller groups. Thus, aggregation increases with concentration, but the largest assemblies are also more dynamic. This observation is consistent with the RDF analysis, where the peak was highest at 79 mM rather than increasing continuously with concentration (Figure 1). This suggests that molecular organization within the aggregate changes at higher concentrations.

In bacterial membrane (POPE:POPG, 8:2) model, fingolimod clearly prefers the membrane interface. Density peaks are observed near the lipid headgroups on both sides of the bilayer. The peak intensity is increasing almost fivefold between 20 and 157 mM. Interestingly, the insertion depth showes the opposite trend. At 20 mM, fingolimod could insert about 0.65 nm into the upper acyl-chain region, whereas at 79 mM and above, the insertion depth decreases to approximately 0.1 nm. This may be due to the formation of larger aggregates, which have less flexibility to penetrate into the bilayer and therefore remain at the membrane surface. APL and lipid chain-order data further suggest that fingolimod mainly affects the membrane surface and headgroup region. Overall, these observations indicate concentration-dependent membrane accumulation accompanied by reduced insertion at higher concentrations.

Fingolimod also forms clusters on the membrane, and their size increases with concentration (Table 2). However, these clusters were smaller than those observed in water, and no single cluster contained nearly all the fingolimod molecules. This may be related to the two-dimensional nature of the lipid surface and interactions with surrounding lipid molecules, which limit the formation of large aggregates. The clusters were also dynamic, continuously forming and breaking, particularly at higher concentrations. These observations suggest that the membrane environment influences the size and organization of fingolimod aggregates.

Further, fingolimod shows a clear preference for negatively charged POPG lipids. RDF analysis shows that fingolimod was found near POPG about 1.6 times more than near POPE at every concentration. This preference may arise from electrostatic attraction between the positively charged amine group of fingolimod and the negatively charged POPG headgroup, together with hydrophobic interactions at the membrane interface. This observation is relevant to bacterial membranes, which contain anionic lipids. Previous studies have also reported that, interactions of fingolimod with bacterial membrane components and concentration-dependent effects on membrane integrity ^25,26^. These findings support the biological relevance of the preferential association of fingolimod with anionic lipids observed in our simulations.

The lateral diffusion of POPG also followed the fingolimod cluster behaviour. It was fastest at 20 mM and slowest at 79 mM, when fingolimod formed larger and more slowly moving clusters that restricted the movement of nearby lipids. At 118 and 157 mM, diffusion partially recovered, possibly due to the redistribution of fingolimod into several smaller and more dynamic clusters. This suggests that the organization of fingolimod molecules, in addition to their concentration, influences membrane lipid dynamics.

The apparent binding energy analysis further shows a concentration-dependent increase in the magnitude of fingolimod–lipid interactions, with the interaction energy becoming more negative from 20 to 157 mM (Figure 6D). The lipid-normalized apparent binding energies were consistently more negative for POPG than for POPE at all concentrations, indicating a stronger average interaction contribution from POPG on a per-lipid basis. These results agree with the RDF analysis and support the preferential association of fingolimod with anionic POPG.

Similar interactions between protonated fingolimod and anionic membrane components have also been reported in previous studies. Together, these findings suggest that electrostatic and hydrophobic interactions contribute to fingolimod association with the bacterial membrane mimic.

Overall, our results suggest that fingolimod self-assembles in water and preferentially accumulates at the bacterial membrane interface, where it interacts more strongly with anionic POPG lipids. At higher concentrations, it forms larger but dynamic surface-associated clusters, resulting in reduced membrane insertion and changes in lipid packing and lateral diffusion. Thus, fingolimod concentration does not simply determine the extent of membrane penetration; its self-assembly and lipid preference also influence bacterial membrane organization. These findings provide molecular-level insight into fingolimod interactions with bacterial membrane lipids and may help to explain its reported antibacterial activity.

## METHODS AND MODELS

### Simulation and Force Field

We used Martini-3-based parametrization for the most commonly found *bacterial membrane* lipids in both Gram positive and Gram-negative bacteria made up of 1 1-Palmitoyl-2-oleoyl-sn-glycero-3-phosphoethanolamine (POPE) and 1-Palmitoyl-2-oleoyl-sn-glycero-3-phospho-(1′-rac-glycerol) (POPG), in the ratio 80:20, respectively. The Martini-3 coarse-grained beads for different lipids molecules and Fingolimod used in the study are illustrated in Figure 1. The simulations were performed using the GROMACS simulation tool (version 2026) at a temperature of 310 K with sodium chloride salts added as counterions to neutralize the system. The Martini-3 CG models for Fingolimod molecule used in this study were obtained using the CG-Param python tool, which has been validated on a wide class of molecules to reproduce water-octanol and water-membrane partition coefficients^27^. The v-rescale thermostat was employed with a coupling constant of 1 ps, and the c-rescale pressure coupling was employed with semiisotropic pressure coupling. The time constant and compressibility for the barostat were set to 12 ps and 3 × 10^−4^ bar^−1^, respectively. The vander Waals interactions were computed within a cutoff distance of 1.1nm. For the membrane simulations, we use 102 POPE and 24 POPG molecules. The total number of solvent beads is 2031. Solvent molecules and ions are, allowed to transport across the periodic boundaries. We performed 1 μs MD simulations three times for each condition. Five independent system compositions were prepared by incorporating 5, 10, 20, 30, or 40 Fingolimod molecules into the POPE/POPG membrane system. These systems correspond to nominal fingolimod concentrations of approximately 20, 39, 79, 118, and 157 mM, respectively, as assigned in the simulation series. We have carried out two sets of simulations to study aggregations behaviours of Fingolimod and for membrane interactions study. The first set of simulations is carried out for only in water consisting of fingolimod at different bulk concentrations (20-157 mM) and second set with same concentrations exposed to the membrane. In membrane drug simulations, the initial condition consists of molecules placed at the top of the extracellular leaflet of the membrane. All parameter files (EM, NVT, NPT and MD) are given in supporting information.

## Analysis

### Fingolimod clustering and aggregation analysis

The self-association of fingolimod was evaluated by identifying clusters of drug molecules within the simulation trajectories. Five independent system compositions were prepared by incorporating 5, 10, 20, 30, or 40 fingolimod molecules into the POPE/POPG membrane system. These systems corresponded to nominal fingolimod concentrations of approximately 20, 39, 79, 118, and 157 mM, respectively, as assigned in the simulation series. Clustering was analysed using the GROMACS gmx clustsize utility with a distance cutoff of 0.6 nm. Drug beads were selected for the analysis, and clusters were identified according to the specified interparticle distance criterion. Because each fingolimod molecule was represented by 7coarse-grained beads, cluster sizes expressed in bead numbers were converted to approximate numbers of drug molecules using the number of beads per fingolimod molecule.

## Calculation of fingolimod–lipid apparent binding energy

Nonbonded apparent binding energy between fingolimod and POPE or POPG were calculated separately using GROMACS energy analysis. Coulombic and Lennard-Jones contributions were combined to obtain the total interaction energy for each drug–lipid pair. The combined interaction energy was calculated as:

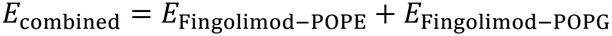

Time-averaged interaction energies and their standard deviations were determined for each concentration. To account for the unequal lipid composition, the interaction energies and standard deviations were normalized by the respective lipid numbers (102 POPE and 24 POPG):

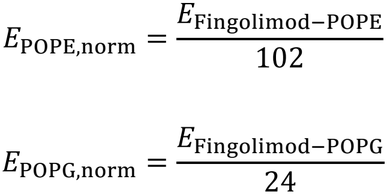

This normalization provided the average interaction-energy contribution per lipid molecule, allowing a more appropriate comparison between POPE and POPG.

## Acknowledgement

We thank Vignan Foundation for Science, Technology and Research (VFSTR, Deemed to be University), Vadlamudi, Guntur for research facility.

