## Supplementary material for "Concentration Dependent Molecular Interactions of Fingolimod with Bacterial Membranes: Insights from MARTINI 3 Coarse-Grained Simulations": SI info

Email Id: *jitendriyas4@gmail.com or drjs_chmstry@vignan.ac.in*


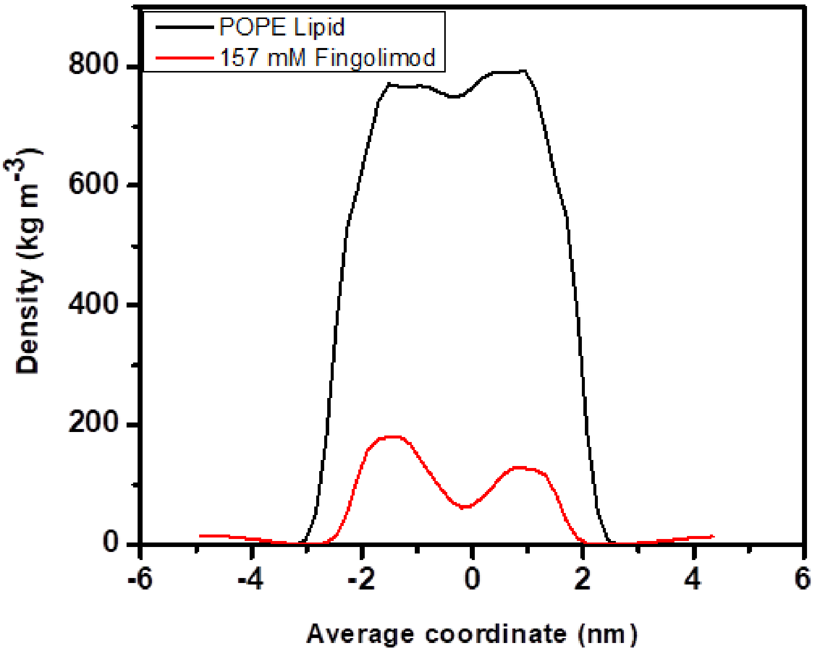


**SI Figure 1:** Density profiles of maximum concentrations of fingolimod (157 mM) and POPE lipids along the bilayer normal.

(A)

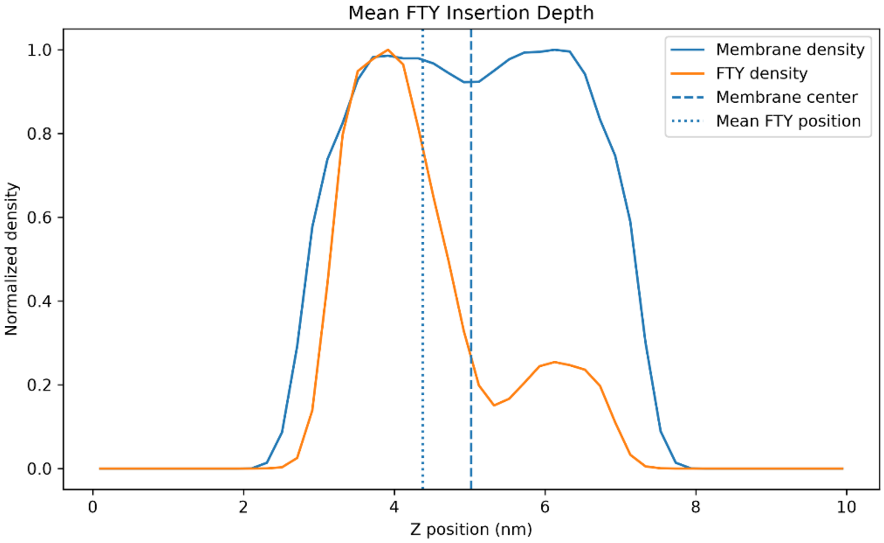

Mean FTY Insertion Depth
Membrane density
FTY density
Membrane center
Mean FTY position
Normalized density
0.0
0.2
0.4
0.6
0.8
1.0
0
2
4
6
8
10
Z position (nm)


(B)

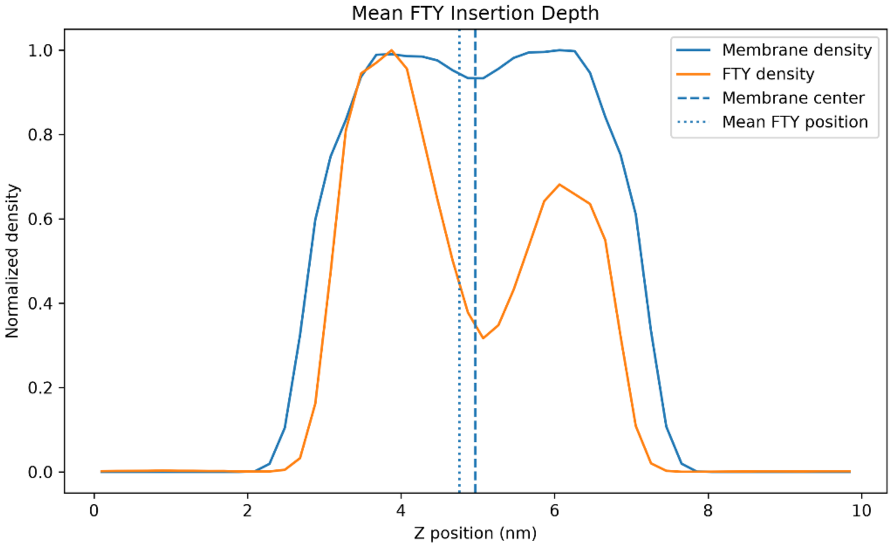

Mean FTY Insertion Depth
Membrane density
FTY density
Membrane center
Mean FTY position
Normalized density
0.0
0.2
0.4
0.6
0.8
1.0
0
2
4
6
8
10
Z position (nm)


(C)

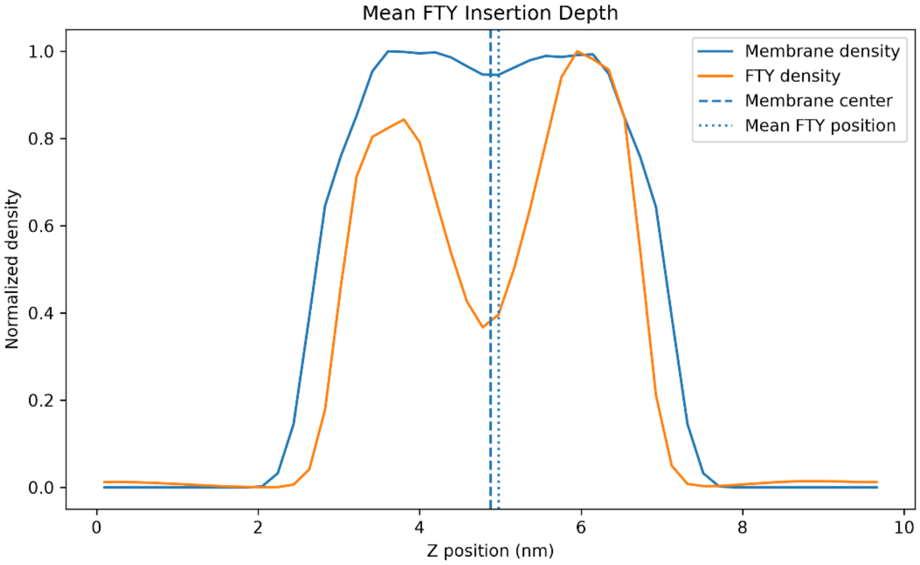

Mean FTY Insertion Depth
Membrane density
FTY density
Membrane center
Mean FTY position
Normalized density
0.0
0.2
0.4
0.6
0.8
1.0
0
2
4
6
8
10
Z position (nm)

(D)

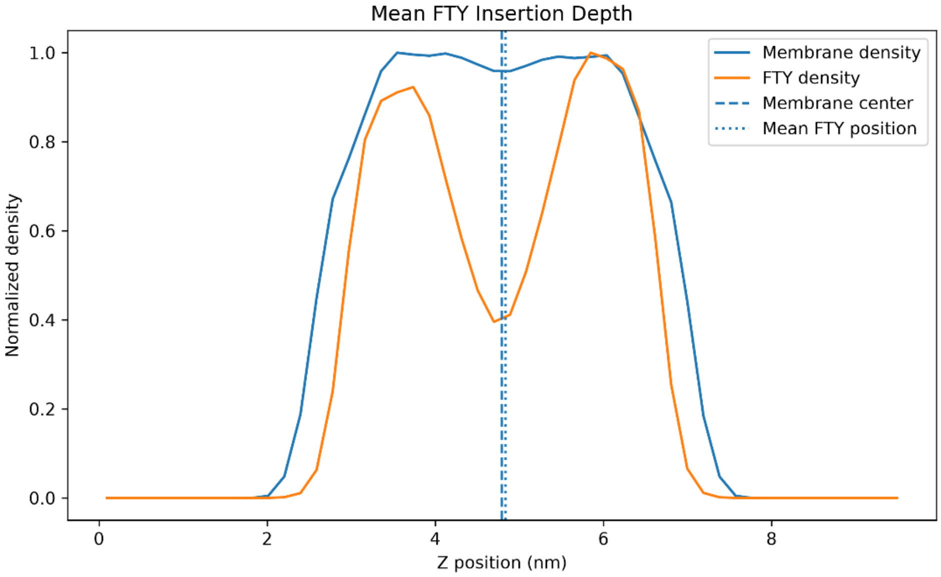


(E)

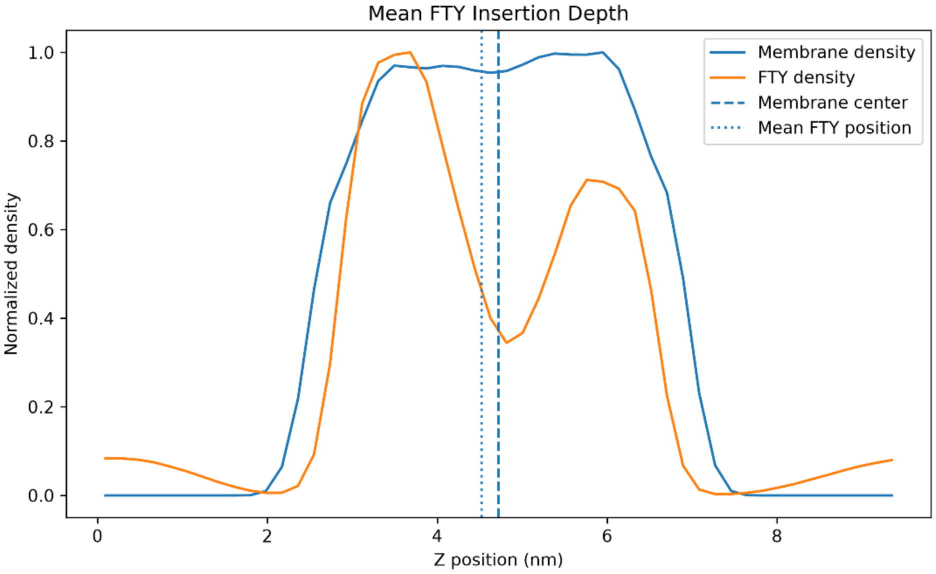


**SI Figure 2:** Membrane insertion depth at different concentrations of fingolimod **(A)** 20 mM, **(B)** 39 mM, **(C)** 79 mM, **(D)** 118 mM, and **(E)** 157 mM along the bilayer normal.
